# Corals as Microbial Habitats: Deviation from Neutral Ecological Theory Reveals Distinct Taxonomic & Functional Assemblages within the Coral Holobiont

**DOI:** 10.64898/2026.12.13.770247

**Authors:** Colin N. Howe, Vivian Y. Li, Estelle Couradeau, David G. Bourne, Mateo López-Victoria, Valeria Pizarro, Juan Maté, Joseph F. Pollock, Betty Gebremariam, Ryan McMinds, Styles Smith, Bette L. Willis, Rebecca Vega Thurber, Mónica Medina, Jesse R. Zaneveld

## Abstract

Understanding the stochastic and selective processes governing the assembly of coral microbiomes can help identify which microbial taxa maintain key non-random relationships within corals. We test the extent to which random processes like ecological drift and dispersal influence microbial distribution among corals by applying a microbial Neutral Community Model (NCM) to an expanded Global Coral Microbiome Project dataset that includes 16S amplicon sequences from Hawaii, Colombia and Panama. This model reveals that neutral processes alone are sufficient to explain most variation in the prevalence of microbial families across corals. Separating microbial families whose prevalence among diverse corals was above, within or below NCM predictions revealed three ecologically distinct groups with unequal biodiversity, functional capabilities, phenotypes and variable relationships with coral hosts. This study applies neutral models to a global collection of coral, uncovers deterministic host-microbe associations, and identifies traits and phenotypes visible to selection within coral holobionts.

## Introduction

The coral microbiota is a complex and dynamic assemblage of microbial life that directly impacts coral health and physiology (*1–6*). In light of the critical role microbial life plays for coral hosts, much research in coral ecology and evolution strive to understand, model and predict how biotic and abiotic factors structure coral holobiont communities (*7–10*). Factors known to shape coral microbiomes include host phylogeny (*11–14*), host health (MacKnight et al., 2021; Maher et al., 2020), host environmental adaptation (*15*, *16*), as well as environmental interactions like macroalgal competition (*17–19*), temperature (*20*, *21*), pollution (*22*) and sedimentation (*23*). Despite numerous observations that explain portions of the variation observed in coral microbiomes, even very careful accounting of known biotic and abiotic factors often leaves substantial portions of that variance unexplained.

Neutral or stochastic processes remain an under-appreciated factor that may contribute to coral microbiome assembly (*24–27*). Community assembly theory has been used to model how random processes such as dispersal and drift influence species diversities across local communities (*28*, *29*). A local community is defined as a group of taxa that interact with each other in a particular habitat (*30*, *31*), while a meta-community comprises several local communities linked through dispersal and governed by processes like selection, ecological drift, diversification, and extinction over time (*30–32*). Neutral ecological theory models species distribution patterns in local communities under a scenario where species are functionally equivalent (*28*, *33*). Although real species almost always have some functional differences, these models have proven important for separating functional interactions (either between species or between species and the environment) from neutral processes. Borrowing from macro-ecological theory, we apply a neutral model to a large 16S amplicon-based coral microbiome dataset to understand how stochastic and selective processes structure coral microbiomes. Under this framework, each coral colony represents a local microbial community and coral reefs represent microbial meta-communities. Thus, coral microbiomes are linked by dispersal, while both dispersal and ecological drift structure local microbial communities. In the resulting meta-community neutral model, the functional or selective differences between microbial taxa with respect to life with coral hosts are neutral (ecologically equivalent) and therefore do not influence the variation in microbial assembly. In cases where there is no selective difference between local microbial communities — as when microbes do not show species-specific preferences between coral hosts — increases in taxon abundance predictably increase taxon prevalence across sites, based purely on the probability of random dispersal. Therefore, the model identifies ‘neutral taxa’ by predicting their prevalence across samples based on their overall abundance in the meta-community. We did not expect all coral-associated microbes would match the conditions assumed by neutral community models. Instead, we separate microbial taxa into two categories based on their fit to these models: those consistent with stochastic (random) assembly and deterministic or non-random assembly (*33*). Through this approach we would leverage patterns of microbial distribution to separate microbes’ ecological roles on corals. Specifically, the sets of microbial taxa whose prevalence deviates significantly above or below neutral model predictions represent taxon assemblages whose distribution is influenced by factors beyond random dispersal in the meta-community. Thus, neutral community models allow us to both identify the relative contribution of non-neutral processes, including niche adaptation, environmental variation and unequal migration, on coral microbiomes overall and for specific microbial taxa.

The Sloan neutral community model (NCM) for bacteria and archaea is a mathematical model that operates on these principles, and thereby simultaneously calculates the relative contributions of niche and neutral processes that shape microbial community assembly (*33*). The NCM model has been used to explain substantial portions of variance in microbial assemblages across human (*34–37*) and insect microbiomes(*38–40*). Some of the terms in the Sloan model are used differently across fields. In this study, prevalence always refers to the percentage of samples in which a microbe is detected, following microbial ecology conventions (i.e. occurrence frequency as used in the neutral theory literature). Abundance refers to the abundance of a microbe across all samples found. We use the term ‘neutrality’ to describe the assemblage pattern of each microbial taxon across the coral host meta-community predicted under NCM, resulting in over-represented (aka above), under-represented (aka below) and neutral (aka neutral) assemblages.

Each taxon that is classified as “above” is more prevalent across samples in a metacommunity than predicted by chance given that taxon’s overall abundance. Taxa that are classified as “below” are less frequent than predicted and “neutral” taxa are those with predicted prevalence within 95% confidence intervals across samples given that taxon’s overall abundance. Taxa that deviate from the NCM model are classified as deterministic (i.e., above or below NCM predictions) and thus are predicted to be either under selection, or subject to other factors that deviate from neutrality (e.g. strongly biased migration due to chemotaxis). Here, we evaluate the relative contributions of stochastic and deterministic factors in shaping coral microbial assemblages across the phylogeny and geographic range of scleractinian corals.

The Global Coral Microbiome Project (GCMP) is a collaborative international research initiative where local partners and researchers collected coral biopsies from 18 scleractinian families (Cnidaria: Hexacorallia) comprising 60 genera and122 species sourced from 7 tropical regions around the world. Coral samples were separated into coral mucus, coral tissue and coral skeleton to identify relationships between microbial communities and coral anatomy (see methods(*3*, *12*). We included a subsets of 1331 GCMP samples sequenced using Illumina HiSeq (*3*) and 688 MiSeq (*12*). Excluding water, sediment and non-scleractinian corals, we added 211 samples from Colombia, 203 from Panama (east & west coast) and 68 from Hawaii to the GCMP MiSeq dataset. MiSeq dataset contained a total of 1127 and HiSeq dataset contained 1202 samples. Both datasets overlap on 809 samples. By using a neutral model (*33*) as our null hypothesis, we first evaluate to what extent coral microbiomes are structured by stochastic processes. This approach also allows us to identify specific microbial taxa whose prevalence deviates from the model and that are therefore predicted to be influenced by non-random factors such as selection. Subsequently, we evaluate if taxonomic and functional landscapes differ between deterministic and stochastic microbial assemblages.

## Results

### Quantifying variation in microbial assemblages driven by stochastic and deterministic factors

Taking a ‘kitchen-sink’ approach, we analyzed all scleractinian samples across regions, compartment, depth and species for MiSeq and HiSeq dataset separately. Our main focus for this study was on the newly updated MiSeq dataset, due to several advantages. These included longer reads (i.e., mean 292 bp, stdev 7.8 bp) that extend over the entire V4 region of the 16S rRNA gene (even in cases when paired reads can’t be merged), and better overall taxonomic resolution from past analyses. We retain and reanalyze HiSeq data primarily as a check on the robustness of results identified with MiSeq.

Neutral processes largely explain the cross-sample prevalence of microbial families from their relative abundances (∼56% of variance in prevalence among MiSeq samples, Fig. 1A; ∼68% on HiSeq, Fig. S1A). Critically, this influence of neutral processes on prevalence coexisted with significant microbial variation in alpha and beta diversity driven by anatomy, geography and host diversity. Microbial beta-diversity in the MiSeq dataset varied significantly between coral compartments (weighted Unifrac, df =2,895, F= 24.60, p < 0.001; Fig. 1C), sampling region (weighted Unifrac, df =8,895, F= 10.26, p < 0.001; SFig. 2A), and coral family (weighted Unifrac, df =16,895, F= 6.084, p < 0.001; SFig. 2B) (Supplemental Data Table 1). Similarly, alpha diversity measured using the Shannon index varied significantly by coral compartment (i.e. mucus, tissue, skeleton) (Linear Regression, adj R^2^ =0.23, df=2,893, F= 11.88, p < 0.001; Fig. 1B), coral families (Linear Regression, adj R^2^ =0.17, df=16,879, F = 12.52, p < 0.001; SFig. 2C), and sampling region (Linear Regression, adj R^2^ =0.05, df = 8,887, F = 7.41, p < 0.001; SFig. 2D; Supplemental Data Table 1).

The HiSeq dataset showed similar overall patterns, albeit with some differences. The neutral model explained somewhat more variation in microbial prevalence than in the MiSeq dataset, likely due to poorer taxonomic resolution (we further quantify the relationship between taxonomic specificity and neutrality below). This neutral variation again coincided with previously reported significant differences in alpha and beta diversity (see Supplemental Data Table 2; SFig. 1A-D; (*12*)). Thus, we find that while neutral processes explain the most variation in microbial prevalence between coral colonies, neutral processes coexist with various factors that have deterministic influences on the biodiversity of coral holobionts.

### The neutrality of coral microbiomes varies across anatomy

Given that neutral and deterministic processes structuring coral microbes co-exist, we explored how the relative influence of these processes varies across anatomy. To compare the relative influence of neutral processes across anatomy, we divided MiSeq and HiSeq datasets each into coral mucus, tissue and skeleton samples. In the MiSeq dataset, coral mucus, tissue and skeleton microbiomes differed in their degree of inferred ecological neutrality. Mucus microbiomes deviated the least from NCM predictions (R^2^ = 0.689; MiSeq data, Fig. 1D), whereas tissue microbiome deviated the most (R^2^ = 0.501; MiSeq data, Fig. 1E), and skeleton microbiomes showed an intermediate amount of deviation (R^2^ = 0.579; MiSeq data, Fig. 1F). This evidence suggests that neutral processes like dispersal and drift may be shaping the microbiome of coral anatomical compartments to different extents. However, we observed that differences in neutrality across compartments were sensitive to sequencing technology and/or differences in regional sampling. In HiSeq data, we observed a similar pattern of higher neutrality in mucus samples (R^2^ = 0.657; HiSeq data, SFig. 1D) than in tissue (R^2^ = 0.636; HiSeq data, SFig. 1E) or skeleton samples (R^2^ = 0.635; HiSeq data, SFig. 1F), though unlike in the MiSeq data these differences were not significant (Supplemental Data Table 2).

**Figure 1.**
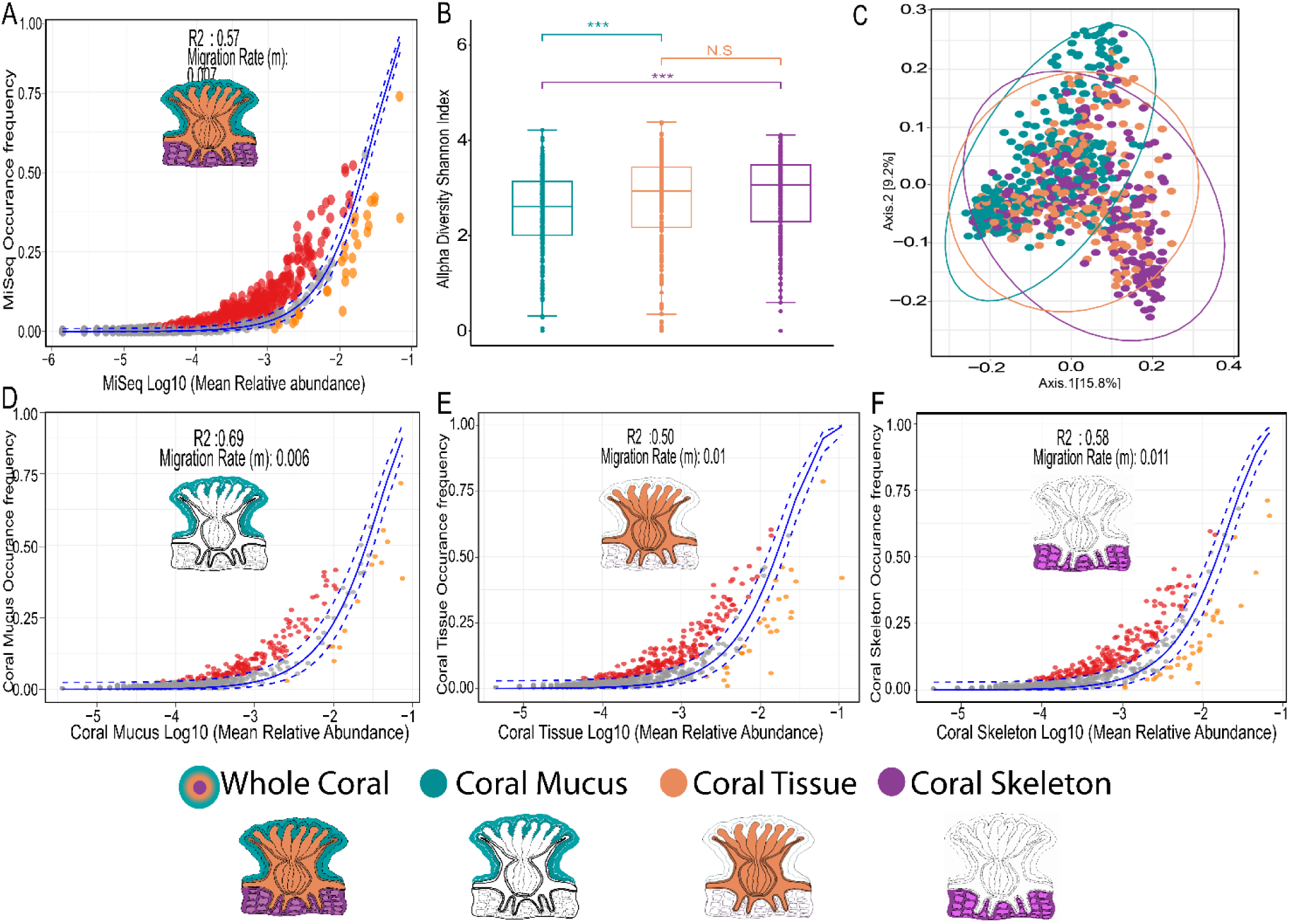
Ecological neutrality of coral microbiomes. **A.** Fit of the GCMP dataset (all coral samples) to a neutral model. Fit to the Sloan neutral model (Sloan et al., 2006) was calculated across all GCMP MiSeq data points representing microbial family-level groups, with log mean relative abundance within samples on the x-axis and prevalence across samples on the y-axis. Samples were rarefied to an even depth of 1000. R^2^ model fit ranges ≦0 (no fit) to 1 (perfect fit). Dotted lines represent the 95% confidence interval for the model fit. Grey points (“Neutral Taxa”) represent microbial family-level taxa that do not significantly differ from the predictions of the Sloan model. Red points (“Above Taxa”) represent microbial family-level taxa with significantly greater prevalence (i.e., occurrence frequency) than would be predicted by the Sloan model based on their abundance within samples, after Bonferroni correction. Orange points (“Below Taxa”) represent taxa with significantly lower prevalence than predicted. **B.** Alpha diversity of coral microbiomes, measured with the Shannon index, divided into mucus (aqua), tissue (orange) and skeleton (purple). **C.** Beta diversity principal coordinate plot grouped by coral compartment. Weighted Unifrac distances were used in PEMANOVA statistical analysis using adonis set at 1000 permutations. **D.** Ecological neutrality of coral mucus microbiomes. As in panel a but calculated for mucus samples only. **E.** Ecological neutrality of coral tissue microbiomes (as in panel a but calculated for tissue samples). **F.** Ecological neutrality of coral skeleton (as in panel a but calculated for skeleton). Significance represented by (*** p<0.001); (**p<0.01); (* p<0.05); (N.S p>0.05). Icons of coral polyp represent the different compartments of coral anatomy sampled. All data for figures are available in Supplemental Data Table 1.

### Evaluating the influence of coral diversity and sample size on inferred neutrality across data subsets

We tested the effects of sampling expeditions on inferred neutrality. In principle, sample size and variation in coral species found during each sampling expedition might influence the fit of microbial prevalence data to neutral models. Some of these sampling expeditions span entire ocean regions and are comprised of diverse coral species. To compare compartments while accounting for regional variation, we partitioned the data, comparing the neutral model fit (R^2^) of mucus, tissue, and skeleton communities for each expedition, such that each region x compartment combination formed one data point (i.e., Hawai’i-skeleton samples). Our results show that after accounting for expedition, coral mucus still consistently showed stronger fit to neutrality compared to tissue (R^2^ =0.31, F(2,19) = 4.275, p < 0.02; Fig. 2A; Supplemental Data Table 3). We again observed similar but non-significant differences in HiSeq data (R^2^ =0.11, F(2,21) = 1.426, p < 0.26) (Fig. 2B) (Supplemental Data Table 3).

We hypothesized that the NCM model fit could be influenced by the phylogenetic diversity of coral hosts sampled from each region (i.e., if hosts are more diverse in one region then perhaps, they exert more habitat filtering on coral microbiomes). To test this idea, we built a multiple linear model with fit to the neutral model as the dependent variable and compartment, coral host phylogenetic diversity using Faith’s PD metric, and ocean region as independent variables. We also tested model fit (R^2^) and migration (*m*) to sample size for each compartment/expedition-number subset. Neither Faith’s PD (R^2^ =-0.02, F(2,20) = 0.5279, p =0.476, SFig. 5A) nor sample size per compartment/expedition-number (R^2^ =0.14, F(1,20) = 3.362, p = 0.08; SFig. 5B) significantly influenced model fit (i.e. R^2^) for the NCM in our linear model (Supplemental Data Table 3). Note that while regular OLS regression of a slope and intercept can never have a negative raw R^2^ value, fit to the curvilinear NCM model predictions will have negative R2 if the curve is worse than a flat line at the average data value. Similarly, we observed a non-significant linear relationship between migration and coral community diversity (Faith’s PD; R^2^ =0.11, F(1,20) = 2.589, p = 0.12 SFig. 5C). We observed no significant linear relationships between coral community Faith’s PD and sample size for either model fit or migration rate with the HiSeq dataset (SFig. 6A-D; Supplemental Data Table 3).

**Figure 2.**
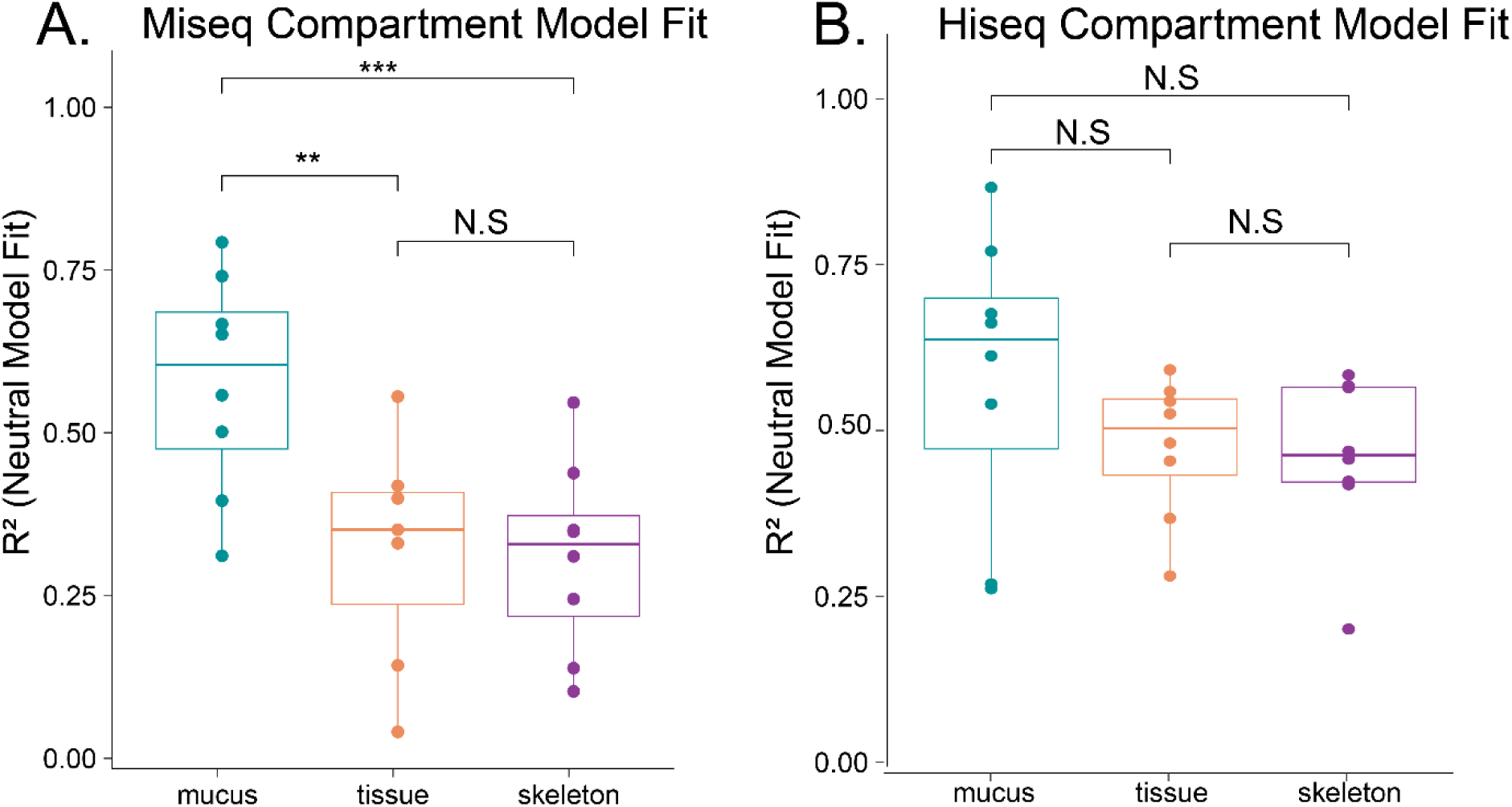
Neutrality of microbes by compartments and regions. Boxplots for Neutral Model fit to the prevalence of microbial family-level taxa in coral mucus tissue and skeleton compartments within sampling expeditions. Each data point represents the R^2^ fit to the Sloan neutral model (Sloan et al., 2006) on the Y-axis for family-level taxa within a single sampling expedition (points) and a single compartment (color) type (i.e., Hawai’i Mucus, Colombia tissue). **A.** MiSeq data. **B.** HiSeq data. R^2^ model fit ranges ≦0 (no fit) to 1 (perfect fit). X-axis categories represent coral mucus (teal), tissue (orange), and skeleton (purple). p-values are from Wilcoxon rank-sum tests. Significance represented by (*** p<0.001); (**p<0.01); (* p<0.05); (N.S p>0.05). All data for figures is available in Supplemental Data Table 3.

### Microbial taxonomic specificity influences the proportion of deterministic and stochastic taxa

The initial model agglomerates microbial taxa at the family level. We reasoned that if key microbial traits that today influence microbial fitness on different coral hosts arose for other reasons during the divergence of microbial families, different taxonomic ranks should show different levels of inferred neutrality. For example, microbial phyla overall may have fewer traits that differentially influence fitness on specific coral species than do microbial families. To test this hypothesis, we re-ran the model for the full MiSeq and HiSeq datasets separated by coral compartment with individual taxa agglomerated at each taxonomic rank from phylum to species level. The results from comparing model fit between compartments at each taxonomic rank (phylum to species), revealed that the lower taxonomic rank, the more the prevalence of its members across coral samples deviated from neutral predictions. This trend was significant and highly predictive in both MiSeq (Linear Regression R^2^ =0.69, F(5,12) = 8.884, p = 0.001; SFig. 4A) and HiSeq (Linear Regression R^2^ =0.75, F(5,12) = 11.69, p < 0.001; SFig. 4B) datasets (Supplemental Data Table 3). Coral microbiomes are almost fully neutral at the level of phylum. At lower taxonomic ranks the NCM is a worse fit, especially in tissue (SFig. 4). This pattern is roughly similar in MiSeq and HiSeq data, though in HiSeq data the falloff in neutrality below the family level appears smaller, perhaps because taxonomic annotation below the family level is often inaccurate when using very short reads. Thus, it appears that microbial traits driving non-neutral distribution patterns across corals are almost absent among phyla (at least those typically found on corals), but common among more recently diverged microbial groups.

### Taxonomic diversity of deterministic microbial assemblages

We sought to subdivide microbial taxa based on how well they fit NCM predictions. This resulted in each microbial family being labelled either ‘above’, ‘neutral’ or ‘below’ based on its observed prevalence relative to NCM predictions. If deviations from the NCM were due to random error, we would expect that diversity for ‘above’ and ‘below’ microbes would be equivalent. Conversely, if these predictions are meaningful, then the diversity of microbes that are prevalent but rarely rise to high abundance (i.e. above taxa) or often high abundant but unequally distributed among samples (i.e. below taxa) represents a novel way to subdivide coral microbiome diversity. We analyzed alpha diversity between ‘above’, ‘below’ and ‘neutral’ taxa only in the MiSeq dataset.

The GCMP MiSeq dataset contained a total of 616 identified microbial families in mucus, 708 families in tissue and 700 families in skeleton samples. Using a rank-sum test we observed significant differences in taxonomic diversity between ‘above’, ‘neutral’ and ‘below’ taxa for coral mucus (Kruskal-Wallis, X^2^ =186.12, = 2, p < 0.001; Fig. 3A), coral tissue (Kruskal-Wallis, X^2^ =288.47, = 2, p < 0.001; Fig. 3B), and coral skeleton (Kruskal-Wallis, X^2^ =218.34, = 2, p < 0.001; Fig. 3C; Supplemental Data Table 4). Mucus samples had an overall total of 8575 microbial families with an average of 26.63 ± 23.78 per 1000 reads. Tissue samples had an overall total of 13905 microbial families with an average of 44.85 ± 32.89 per 1000 reads.

Skeleton samples had an overall total of 11139 families with an average of 29.45 ± 29.45 per 1000 reads. Microbial families classified as ‘above’ taxa had by far the highest median diversity per sample (mucus =19.6; tissue = 35.4; skeleton =33.1). In contrast, microbes classified as ‘below’ taxa had a low median count per sample (mucus = 13 tissue =4.2, skeleton = 5.1), as did microbes classified as neutral (mucus = 5.5 tissue = 6.4, skeleton = 6.4) (Supplemental Data Table 4).

### Overlap of microbial assemblages across coral anatomy

Microbial taxa were independently assigned to categories of neutrality based on coral mucus, tissue and skeleton samples. Therefore, comparing ‘above’, ‘neutral’ and ‘below’ taxa across anatomy could reveal whether drivers of non-neutral microbial distributions are the same or different in coral mucus, tissue and skeleton. Taxonomic overlap between compartments was evaluated by comparing the number of ‘above’, ‘neutral’ and ‘below’ taxa shared across coral mucus, tissue and skeleton. We found that 192 taxa were consistently categorized as ‘neutral’ across mucus, tissue and skeleton compartments, with mucus containing the majority of ‘neutral’ taxa (102 families; SFig. 7B; Supplemental Data Table 4). We found 97 microbial families that consistently deviated ‘above’ NCM predictions across compartments, with tissue and skeleton containing most of the ‘above’ taxa (68 shared; 35 Tissue; 36 skeleton; 22 mucus, SFig.7A; Supplemental Data Table 4). We identified only 10 bacterial families that were consistently and independently predicted as a ‘below’ taxa by the neutral model in mucus, tissue and skeleton. They included members from the families Endozoicomonadaceae, Rhodobacteriaceae, Comamonadaceae, Vibrionaceae, Burkholderiaceae, Moraxellaceae, Streptococcaceae, Beijerinckiaceae, Fokiniaceae and Terasakiellaceae (SFig. 7C; Supplemental Data Table 4).

**Figure 3.**
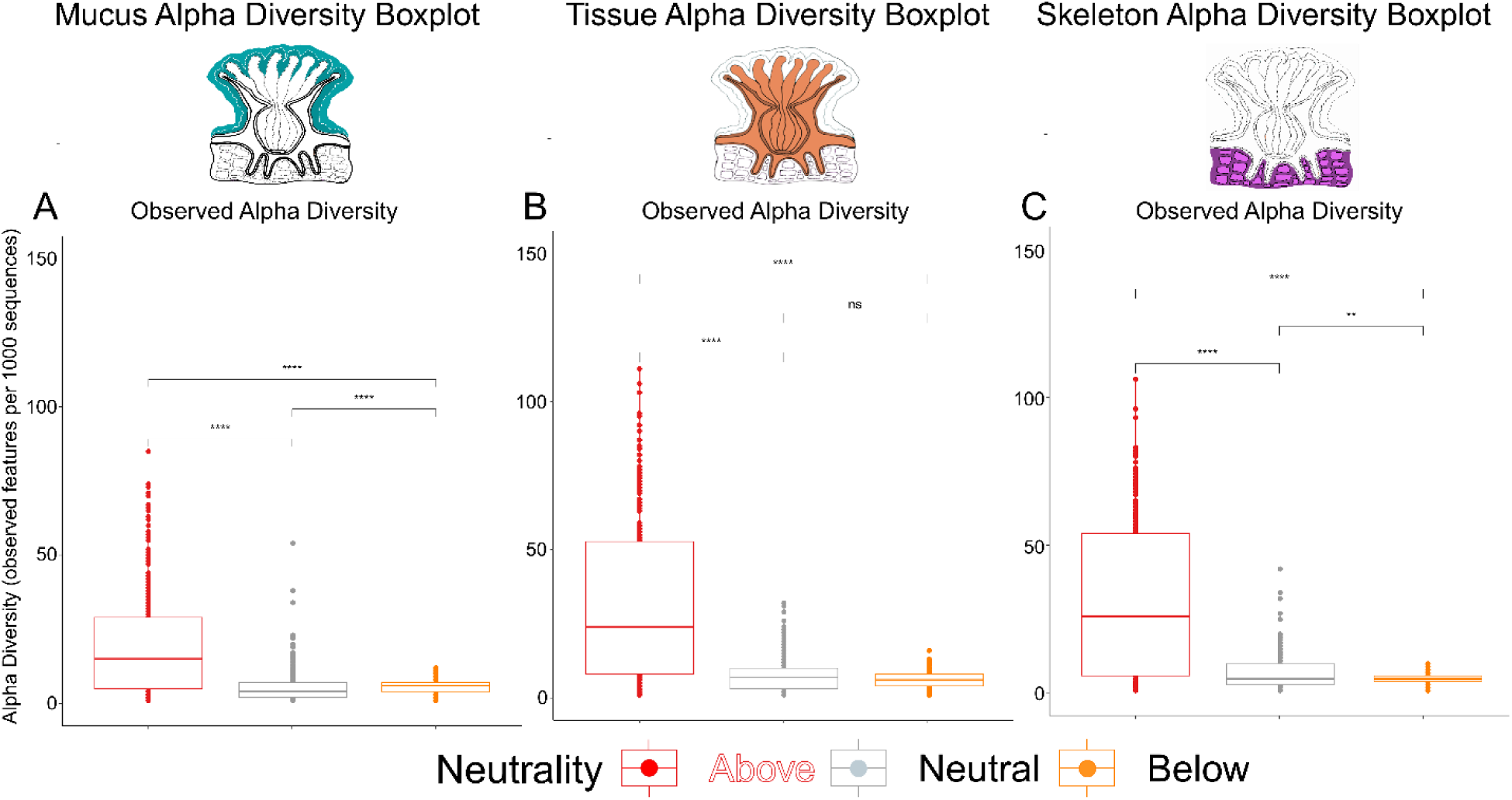
Alpha diversity assessed using observed features. Boxplot with alpha diversity of taxa with prevalences above, at or below neutral theory expectations with a panel for each coral compartment with coral icon for mucus (teal) tissue (orange) and skeleton (purple). Hereafter we refer to distinct assemblage count as ‘above (red)’, ‘neutral (grey)’ and ‘below (orange)’ microbes. **A.** First panel plots alpha diversity (count data) for mucus samples **B.** Second panel plots alpha diversity (count data) for tissue **C.** Third panel plots alpha diversity (count data) for skeleton samples. Significant differences calculated using Wilcoxon rank sum test analysis in R. Significance represented by (*** p<0.001); (**p<0.01); (* p<0.05); (N.S p>0.05). All data for figures is available in Supplemental Data Table 4.

### Comparing functional profiles of neutral taxa between compartments

If some microbes disperse neutrally between corals and sites, it is tempting to speculate that they might also disperse neutrally across coral anatomy. If so, we would expect to see few differences in functional potential across anatomy in ‘neutral’ taxa — whereas microbes that are above or below the NCM predictions would show greater functional differences between compartments. To test this hypothesis, we assigned predicted functional profiles to all microbes in the dataset using PICRUSt2 (*41*). We directly compared log-fold change in MetaCyc second-level ontology for pathway abundances (*42*) for each category of microbes defined by the NCM between compartments (e.g., mucus, above vs. below), and used q-values calculated through ANCOM-BC2 (*43*) to control type I error due to multiple comparisons. Differential abundance analysis from ANCOM-BC2 revealed that taxa defined as ‘neutral’ for each compartment, were largely similar in pathway abundances despite being from different anatomical sites (Fig 4; left panel). Specifically, the neutral pool of microbes is functionally similar in pathway contributions across coral compartments except for higher cell structure biosynthesis pathway abundance in mucus compared with skeleton (LFC = 0.43, SE = 0.14, q = 2.3×10⁻^3^; Fig Fig 4; left panel).

In contrast, microbes that deviated from neutral predictions showed many significant functional differences across compartments, including 18 significant MetaCyc pathway differences between ‘above taxa’ across compartments and 36 between ‘below taxa’ across compartments. Between ‘above’ taxa, we find the largest log-fold difference across compartments was in ethylmalonyl-CoA pathway abundances (LFC = 1.44, SE = 0.19, q = 9.26×10⁻^13^; Fig 4; left panel) and chlorinate compound degradation pathways (LFC = 1.17, SE = 0.21, q = 2.7×10⁻^6^; Fig 4; left panel) in skeleton compared to mucus. Across ‘below’ taxa, the largest log-fold differences were in aromatic compound degradation abundances. These were enriched in skeleton ‘below’ taxa compared to tissue (LFC = 0.43, SE = 0.14, q = 2.3×10⁻^3^; Fig 4; left panel) and mucus ‘below’ taxa (LFC = 0.43, SE = 0.14, q = 2.3×10⁻^3^; Fig 4; left panel).

### Microbial trait prediction for deterministic and stochastic assemblages within coral compartments

We next tested how classes of microbes defined by the NCM functionally differed within compartments (Fig. 4; right panel). If neutral theory predictions were unrelated to processes underlying microbial ecology, we should expect only random associations in functional traits between deterministic and stochastic taxa in the same compartment. Using Metacyc second-level ontology classes we found that ‘neutral’ taxa differed from deterministic taxa across 65 functional pathways in mucus, 69 in tissue and 66 in skeleton samples. We observed the largest log-fold difference in degradation, utilization and assimilation pathways. These pathways were more abundant in ‘below’ taxa than ‘neutral’ taxa in coral mucus (LFC = 3.41, SE = 0.20, q = 2.9×10⁻^59^; Fig 4; right panel), tissue (LFC = 2.88, SE = 0.24, q = 1.02×10⁻^30^; Fig 4; right panel) and skeleton (LFC = 2.25, SE = 0.21, q = 3.52×10⁻^24^; Fig 4; right panel; Supplemental Data Table 5). ‘Below’ taxa also accounted for the next largest functional difference. Ethylmalonyl-CoA pathways were enriched in ‘below’ taxa compared to ‘neutral taxa’ in mucus (LFC = 3.61, SE = 0.19, q = 1.59×10⁻^39^), tissue (LFC = 2.38, SE = 0.22, q = 1.11×10⁻^23^) and skeleton (LFC = 1.23, SE = 0.20, q = 2.57×10⁻^08^; Fig 4 right panel; Supplemental Data Table 5). The ‘above’ taxa contained higher abundances of respiration pathway genes than ‘neutral’ taxa in tissue (LFC = 1.22, SE = 0.16, q = 1.88×10⁻^12^) and skeleton (LFC = 1.04, SE = 0.14, q = 7.64×10⁻^11^). Above taxa also contained significantly higher respiration pathway abundance compared to ‘below’ taxa in mucus (LFC = 1.72, SE = 0.14, q = 7.39x10⁻^32^), tissue (LFC = 2.58, SE = 0.17, q = 1.53×10⁻^48^) and skeleton (LFC = 2.86, SE = 0.14, q = 5.15×10⁻^80^; Fig 4.; Supplemental Data Table 5). The only pathway that showed no significant variation across the entire dataset was glycolysis (padj > 0.05; Fig. 4; right panel; Supplemental Data Table 5).

### Comparing phenotypic predictions across neutrality and compartments

If patterns of distribution detected by the NCM are meaningful, then deterministic taxa may be enriched in traits that influence survival or migration across coral host species and/or sites. Our taxonomic overlap analysis suggested that coral anatomy and distribution patterns of microbial taxa likely interact. Our previous results only show pairwise comparisons in predicted pathway abundance among microbial taxa in different categories of neutrality within coral compartments, but not across all conditions considered together, and not in terms of broad microbial phenotypes.

To evaluate these interactions in a more holistic way, we tested for any interaction between neutrality and compartment for predicted phenotypes. We assigned trait prediction using Bugbase (*44*), analyzed the data using an ordered beta regression on each phenotypic trait, then compared across all compartments and neutral model categories (*45*). Combinations of compartment and neutrality (e.g. mucus ‘above’, mucus ‘neutral’, etc) were included as a fixed effect and sample IDs as a random intercept.

Each predicted phenotype analyzed using Bugbase differed significantly across categories of prevalence and anatomy after accounting for multiple comparisons (SFig. 8). Some of the strongest variation was observed for traits associated with facultative anaerobic metabolism (Wald Test X^2^ = 198.384, df = 8, p < 0.001), aerobic traits (Wald Test X^2^ = 116.584, df = 8, p < 0.001) followed by gram negative (Wald Test X^2^ = 71.776, df = 8, p < 0.001) and gram-positive bacteria (Wald Test X^2^ = 70.728, df = 8, p < 0.001; Supplemental Data Table 6). We observed the weakest, though still significant, variation in nitrogen fixation from ammonia (Wald Test X^2^ =15.536, df = 8, p =0.495) (SFig. 8; Supplemental Data Table 6). Tukey’s HSD analysis showed significant variation between each compartment x neutral category pair (e.g., mucus above & tissue below). Our results show facultative anaerobic metabolism was significantly enriched in the mucus below and tissue below category. However, it was not significantly different in the skeleton ‘below’ category compared to ‘neutral’ and ‘above’ categories in mucus and tissue (SFig. 8; Supplemental Data Table 6).

**Figure 4.**
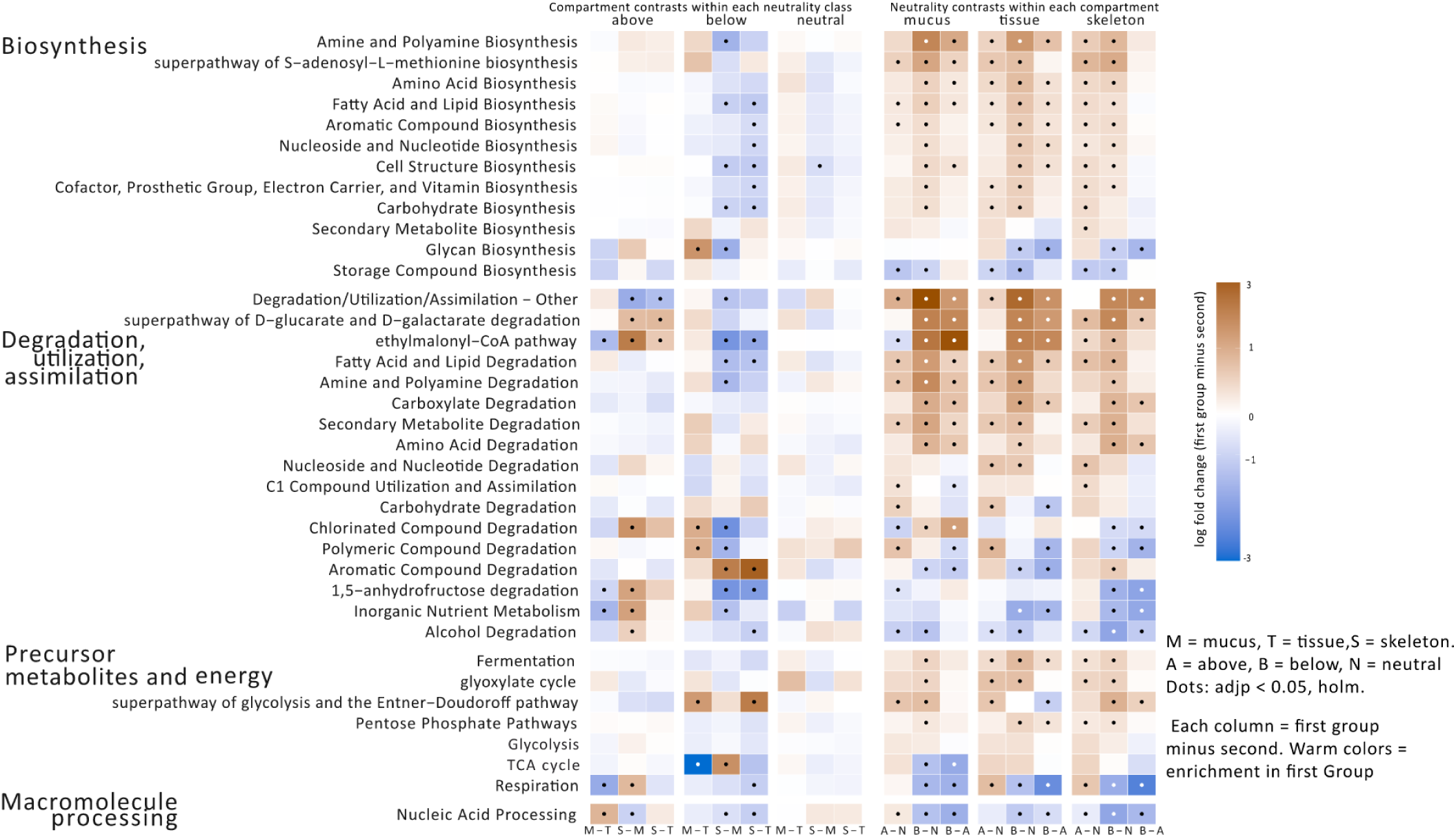
Differential abundance in logfold change between coral anatomy and microbial neutrality. The heatmap represents logfold change in pathway abundances between two categories within compartment or neutrality. The first three panels compare pathway abundances within Neutral Categories between compartments. Second three panels compare pathway abundances within compartment between neutrality. Each block is a group comparison in logfold changes in the pathway abundances for each pathway (Above: mucus vs tissue; Skeleton: Above vs Neutral). Warm color represents higher logfold change in the first group. Cold colors represent a higher logfold difference in the second group. Dots represent significant differences between groups in pathway abundances. Significant logfold differences were calculated using ANCOM-BC2 q-values (q < 0.05, Holms method). The data from this heatmap are available in Supplemental Data Table 5.

## Discussion

### Stochastic processes explain significant proportion of coral microbial assembly

Applying neutral ecological theory to analyze selective and stochastic microbial assembly remains a powerful yet underappreciated approach in coral microbiome science. In this study, we use neutral theory to identify which coral microbial assemblages form stochastic or deterministic associations with coral hosts. Despite significant differences in samples across both GCMP datasets that include different anatomical parts from multiple coral species sampled across multiple oceans, our results show that the Sloan NCM explained most of the variance in microbial prevalence across these samples. Similar to the landscape of the human genome where only a small portion of alleles are predicted to be under selection (*46*), only a relative handful of microbial taxa found in coral holobionts show patterns of distribution consistent with strong selective processes. The explanatory power of neutral processes does not contradict but rather co-exists with the interaction of important non-neutral niche- or trait-based processes between coral families and regions, as well as methodological differences based on sequencing method (i.e., MiSeq vs.HiSeq). Considering the differences in alpha and beta diversity between compartments highlight how both selective and neutral forces contribute to overall coral community composition. Neutral processes structure coral microbiomes to a greater extent, with only a portion of the variation in coral microbiomes driven by trait-based differences between the microbial taxa that live within different coral host species. A minority of coral-associated microbial families show any evidence of deviating from neutrality within coral compartments, consistent with the rarity of strong host association or host-microbial co-phylogeny in past reports(*12*, *47*, *48*). Interestingly, functional pathway abundances for ‘neutral’ microbial taxa in coral mucus, tissue and skeleton were mostly homogenous (Fig 4; left panel), despite neutrality being assessed independently across these three anatomical compartments. In contrast, taxonomic and functional comparisons between deterministic or non-random microbial assemblages revealed significant variation within compartments (Fig 4; right panel). This provides more confidence that NCM predictions for stochastic and deterministic taxa are indeed meaningful. Regardless of coral anatomy, our comparative analysis shows NCMs are able to detect selective differences between neutral and non-neutral taxa.

### Coral mucus microbiota are structured largely by stochastic assembly

Across the GCMP dataset, we found mucus microbial communities consistently deviated less from NCM predictions compared to tissue and skeleton microbiomes. The strong fit of neutral models to the prevalence of microbes in coral mucus persisted across variation in host diversity, host anatomy, sampling country and the taxonomic rank at which microbes were grouped. We also found a higher number of neutral microbial families in coral mucus. Stronger fit to NCM predictions suggests ecological drift and random dispersal are enough to explain most of the variation in which microbial families are present in the mucus of different coral species. Importantly, we compare among coral samples but not between corals and their environment, so these results do not imply that the presence of microbes in coral mucus is necessarily neutral relative to environmental sediment and water microbiomes.

Corals use mucus for a variety of processes including defense, feeding, and shedding (*49*, *50*). Every time fresh mucus is secreted, microbial taxa are recruited into it either from the seawater or host, colonizing and forming assemblages. Because the early stages of this ongoing process involve migration of microbes into the mucus, it is perhaps not surprising that mucus microbes, show the smallest deviations from neutrality. Any shedding or mucus turnover may result in ecological drift as random subsets of the microbial population are released into the water column. Therefore, despite tangible trait differences between microbial taxa found in mucus, these differences may contribute less to their ability to colonize coral mucus. Some coral species are known to regulate their microbiome by releasing bacteria into mucus during nutrient exposure and subsequently shedding the mucus secretion(*17*, *51*). Although not measured here, it seems likely that selection by host factors (e.g., antimicrobial peptides and sugars), and stochastic effects (e.g. random shedding of mucus-associated microbes) may all constantly restructure the microbial assemblages found in coral mucus (*17*, *49*, *51*). In some cases, the two probably interact, as when the order of new microbe arrivals influences the outcome of subsequent microbe-microbe interactions (e.g., priority effects). However, the high degree of fit to neutral models among diverse coral mucus microbiomes suggests that whatever deterministic and selective factors govern coral mucus, they are much smaller in degree than corresponding selective factors in coral tissue and skeleton.

In contrast to the stochasticity of coral mucus microbiomes, our results show that non-neutral, host- and/or microbe-specific differences drive a higher proportion of microbial taxa in tissue and skeleton. This observation could be explained by differences in survival, reproduction and/or migration between coral species, anatomy, and inter-microbial competition that influences the assemblages found in tissue and skeleton. Microbes that live within coral tissue necessarily interact with host cells yet must avoid triggering lysosomal digestion by the host, whose innate immune response can also be species-specific. For example, TIR-domain-containing genes such as Toll-like receptors and IL-1R receptors vary greatly between coral species(*52*, *53*). While coral skeletons are also impacted by host immune systems (*54*) the endolithic environment contains several micro-niches found across a porous but narrow physicochemical gradient that structures community assembly by distances from the host (*55*, *56*). Species-specific skeletal organic matrix proteins and unique gene expression of biomineralization facilitates species-specific skeletal environments that vary across Scleractinia (*57*). Although neutral processes are sufficient to explain a majority of the variation in coral microbiomes, coral anatomy differs in numerous distinct ways that structure the microbiomes by strong host and physicochemical gradients. Ultimately the variation across mucus, tissue and skeleton shows an uneven proportion of stochastic and selective forces that influence the microbial diversity and composition we find across scleractinian corals.

### Deviations from neutral model predictions uncover deterministic host-microbe interactions

Our analysis finds important distinctions in taxonomic and functional diversity between ‘neutral’ and non-neutral taxa, supporting the robustness of neutral theory in explaining variation in coral microbiomes. These differences are linked to the distinct assemblage patterns across scleractinian hosts and are best explained by selective processes, although unequal migration may also contribute in some cases. This dataset represents a single snapshot in time of microbial assemblages across coral hosts and thus we highlight correlations between taxonomic and functional patterns that separate above, neutral and below pools of microbiota. These patterns represent promising avenues for future manipulative studies focused on microbial interventions in cnidarian model systems. From here we provide potential selective processes that lead to abundant taxa with low prevalence (below) and highly prevalent taxa with low abundances (above) on average.

### Broadly distributed taxa are capable of colonizing multiple coral species despite low relative abundances

The broad distribution of over-represented taxa across GCMP coral species provides evidence for a cohort of proficient coral colonizers which we interpret as coral holobiont generalists. While these taxa maintain low abundances on average, they are found in more coral species than expected by random chance. These taxa are also the most diverse compared to ‘neutral’ or ‘below’ taxa, with an average of 29 distinct ‘above’ microbial families across each coral compartment microbiome. In total, 97 microbial families from 25 distinct phyla independently deviated ‘above’ coral mucus tissue and skeleton (SFig 7). These families include representatives of multiple known coral-associated bacterial phyla including Proteobacteria, Bacteroidota, Nitrospirota, Desulfobacterota, Campilobacterota, Chloroflexota and Cyanobacteria, and a major archaeal phyla, Nanoarchaeota (*47*, *58–60*). Families in the phyla Acidobacteriota, Cyanobacteria, Proteobacteria were consistently either above or neutral across coral microbiomes and never deviated below model predictions. Despite these trends, our analysis of taxonomic ranks showed that bacterial phyla themselves, rarely deviated from neutral predictions. Instead, any traits that cause microbes to deviate from neutral distribution patterns appear to be enriched at more specific taxonomic ranks, generally representing more recent divergences in microbial evolution.

Previous studies identify core coral microbiota as important members defined by their frequency (*47*, *58*, *60*) or persistence within a niche across spatio-temporal scales (*61*, *62*). Applied to core microbiomes, neutral theory may help separate out high-abundance high-prevalence microbes that are ‘core’ only by virtue of abundance in some samples and dispersal to others (i.e. source-sink dynamics) and contrast them with low-abundance high-prevalence microbes that demand a non-neutral explanation for their broad presence across coral hosts. Our approach identifies ‘above taxa’ capable of colonizing multiple coral species, but whose distribution cannot be accounted for by neutral migration processes. Because these ‘above’ microbes are not species-specific, any influence they have on coral physiology may apply to multiple coral hosts. As such, this pool of microbes may be of special interest in research on coral probiotics.

### Biosynthesis and metabolic pathways differentiate ‘above’ taxa

Deviations from neutral theory suggest a non-random process underlies the community assembly of ‘above’ taxa. Using pathway abundances from PICRUSt2, we find ‘above’ taxa contain significantly higher pathway contributions to glycan biosynthesis, inorganic nutrient metabolism, polymeric compound degradation and nucleic acid processing pathways. Among ‘above’ taxa, Acidobacteriota has previously been shown to be biosynthetically rich, containing 15 or more biosynthetic gene clusters (BGC) encoding several non-ribosomal peptide synthetases and type I polyketide synthases (*14*). Respiration and in some cases fermentation pathways were also enriched in ‘above’ taxa. This finding overlaps with Bugbase functional annotation results that show ‘above’ taxa were enriched in strict aerobic and anaerobic metabolism but not facultative anaerobic metabolism and were composed mainly of Gram-negative taxa. Bugbase annotations of nitrogen fixation and sulphur reduction phenotypes were consistently enriched in ‘above’ taxa in tissue. Coral microbiomes are known to be comprised of a low abundant assemblage of nitrogen-fixing bacteria (*63–66*) and sulphur reducing bacteria involved in dimethylsulphoniopropionate (DMSP) metabolism (*67–69*). Nitrogen fixation and sulphur reduction have a critical role in recycling metabolites linked to coral holobiont health (*70*, *71*). Thus, ‘above’ taxa may be biologically relevant to coral physiology thanks to the important biological processes they perform, despite their lower abundances within each colony.

### Narrowly distributed taxa contain opportunists and host-restricted mutualists

In contrast to the above assemblages, our results find taxa that deviated “below” model predictions represent a host-taxon-specific relationship where the specific taxon and not just a broad category of function matters in its ability to not only colonize but dominate the microbiome of certain coral species (*72*). Interestingly, several ‘below’ taxa are regularly found in seemingly healthy coral holobionts, yet can also be associated with coral disease. Our findings blur the lines between beneficial and opportunistic interactions that limit the frequency of highly abundant taxa. Two of the most notable groups include the Endozoicomonadaceae, a well-known commensal taxon in cnidarians (*60*, *73*); and Vibrionaceae, a well-known family associated with disease(*74–76*). Below taxa such as Endozoicomonadaceae and Moraxellaceae were previously classified as phylosymbiotic, showing co-phylogeny with coral hosts over some branches of the coral tree (*12*). Indeed, restriction of a microbe to only certain branches of the coral tree would typically cause it to appear as a ‘below’ microbe in NCM analysis due to the contrast between its high abundance in preferred hosts and absence in many other corals. Whereas ‘above’ microbes may be of interest as probiotics due to their presence in phylogenetically and regionally diverse coral samples, ‘below’ microbes are likely to be enriched in taxa that contribute to physiological differences between coral species. For example, *Endozoicomonas* bacteria associated with coral tissue also appear to correlate with both host disease susceptibility and growth rate, which has been interpreted as a possible microbe-mediated trade-off in life-history strategy (*3*).

In addition to taxonomically restricted commensals or mutualists, we identified several bacterial families whose members may represent opportunistic pathogens or be disease-associated in corals. These include families Vibrionaceae, Rhodobacteraceae, Moraxellaceae and Burkholderiaceae (*19*, *77*, *78*). Rhodobacteria have been seen to increase in stressed corals (*78*), family Rhodobacteriaceae has been associated with coral-algal competition (*19*), while in laboratory experiments, *Vibrio* infection drove secondary blooms of Rhodobacteriaceae (*79*). However, more research is needed to fully describe the effects of members of family Rhodobacteriaceae and other ‘below’ microbes on corals. At least some of those effects appear to vary quickly over evolution and may be strain specific. For example, Rhodobacteriaceae in genus *Ruegeria* show strain-specific differences in genome reduction, insertion sequence proliferation, and contribution to host thermal resistance in *Exaiptasia*(*80*). Comamonadaceae and Moraxellaceae are known to belong to core coral microbiome members with variation driven by season (*81*) and coastal pollution (*82*). Despite limited data for co-evolutionary relationships between corals and bacteria, one study found evidence for Comamonadaceae genome-reduction in hydrozoans (*5*, *83*) suggesting at least some strains may have an obligate relationship with cnidarian hosts.

### Degradation assimilation and utilization pathways linked to below-taxa’s dominance in coral microbiomes

There was a striking difference in alpha diversity between ‘above’ and ‘below’ taxa, with only 10 microbial families that deviating below NCM predictions independently in each coral compartment (SFig. 7). Although we found the lowest diversity in the pool of ‘below’ taxa, their functional landscape was enriched with pathways involved in the production and consumption of sugar, amine and polyamine and fatty acids, mainly in mucus and tissue. The highest log-fold change in both pools of deterministic taxa compared to neutral, occurred in degradation/ utilization/ assimilation pathways, which were enriched in ‘below’ taxa containing the highest pathway abundances. For example, the ethylmalonyl-CoA pathway, involved with assimilating carbon into cellular building blocks in bacteria (*84*), was enriched in both pools of deterministic taxa with ‘below’taxa containing the highest pathway abundances. The ethylmalonyl-CoA pathway is a unique approach to carbon assimilation for bacteria that lack an isocitrate lyase, a key enzyme that is critical to the glyoxylate cycle, a central carbon metabolism pathway for most organisms (*85*). Efficient resource acquisition linked to ‘below’ taxa supports the capacity to maintain large populations within each colony.

With Bugbase annotations, we found that ‘below’ taxa consistently showed significant enrichment in facultative anaerobic metabolism. The capacity to facultatively shift metabolism could be an advantage to survive the profound swings in oxygen conditions detected inside coral tissue and mucus (*86*). Significant amounts of oxygen are produced daily as a byproduct of Symbiodiniaceae photosynthesis causing a diurnal shift in micro-habitats for bacterial and archaeal members of the coral holobiont (*86–90*). At night, coral respiration competes for oxygen, switching the holobiont from hyperoxic (daytime) to anoxic (night-time). These shifts in anoxic/hyperoxic conditions have been found to influence relevant microbial niches including the coral gastrovascular system (*86*, *87*) as well as coral mucus(*49*) and skeleton (*88*). This evidence supports our finding that enrichment of facultative metabolism in ‘below taxa’ from mucus and tissue compartments and no difference in the skeleton compartment. Although oxygen concentrations can exceed 400% during the day compared to night, there are some regions of the gastrodermis at the base near the skeleton that are consistently anaerobic (*87*).

These types of habitats within coral bodies may provide a refuge for strict metabolic taxa that would otherwise not survive repeated exposure. Under healthy conditions, facultative anaerobic metabolism may be a key factor that determines whether a microbial taxon can become a below taxon that dominates the coral habitats they are found. In contrast, above assemblages are characterized by stricter aerobic or anaerobic metabolism and may represent functionally rich taxa capable of colonizing multiple habitats, with ecological trade-offs that are linked to abundance.

### Conclusion

Distilled from a large and complex microbial dataset, we identify taxonomically and functionally relevant host-microbe interactions by quantifying the relative contributions between selective and neutral processes that structure coral microbial assembly. In doing so, we provide a novel perspective on the ecology of coral anatomy and core members of coral microbiomes. We find that neutral processes explain large portions of variation in complex microbial systems, even when strong and well-known selective processes are also present.

The characterization of microbial taxa by their neutrality could allow future studies to compare ecological structure in visibly healthy corals (representing a comparative baseline for stochastic assembly) to the patterns found in coral bleaching or disease. The added context of bleaching or disease states could unearth taxa that form mutualistic relationships while coral hosts are healthy but shift to antagonistic interactions under stress. Mutualism and antagonism are not always fixed in host-microbe relationships and can change under varying biotic and abiotic factors (*91*, *92*). Past studies have sometimes observed blooms of opportunistic taxa in corals stressed by heat, cold or competition with macroalgae (e.g. *19*). Taxa that deviate above NCM prediction during healthy states yet deviate below model predictions in disease or stressed states could represent either opportunistic pathogens or former mutualists that shift to antagonism under stress. Taxon-specific selective processes can be seen when stochastic taxa shift to deterministic assemblages under stressed conditions. Comparative analysis between healthy and stressed corals would provide more context regarding the mutualistic to antagonistic paradigm of host-microbe interactions which was beyond the scope of this study. Characterizing the neutral processes that govern host microbial assembly, maintenance and turnover has emerged as a frontier in microbial ecology (*32*, *93*). This study provides a framework for future research on microbial interventions that aim to augment and support coral holobiont health and stability.

## Methods

### Sample preparation

Total DNA was extracted from coral samples and prokaryotic small subunit ribosomal (16S rRNA) gene amplicon sequences were retrieved from the Global Coral Microbiome Project (GCMP). We included a total of 689 samples from a previously published Australia dataset (Pollock et al., 2018) (Illumina MiSeq data) and 1440 samples of Illumina HiSeq data from Epstein et al. (2025). Our study incorporates new MiSeq data from 73 samples collected from Hawai’i in the Northern Pacific (expedition ‘E15’), 176 samples from the eastern coast of Panamá (E2) and 157 samples from three coral reefs Varadero, Baru and Rosario reef (E12) located near Cartagena Bay (E5) in Colombia. In total, our dataset includes 1186 MiSeq samples and 1202 HiSeq samples from scleractinian corals excluding outgroups and environmental samples. Coral mucus was collected *in situ* using a 10 ml sterile syringe that was used to draw mucus directly from the surface of the colony. Hammer and chisel or bone shears were used to collect skeleton and tissue compartments from coral colonies using sterilized tools and stored in WhirlPaks (Nasco Sampling, Madison, WI). All samples were frozen using liquid nitrogen as soon as they reached the surface. In a controlled environment, excess mucus was washed from tissue/skeleton samples with sterile seawater and the tissue was removed using sterilized air and an airgun pressurized between 800 and 2000 PSI. Denuded skeleton fragments were homogenized into powder stored in PowerSoil DNA Isolation kit (MoBio Laboratories, Carlsbad, CA; now Qiagen, Venlo, Netherlands) bead tubes, that contain a guanidinium preservative and stored at -80℃ for future DNA extraction. Bacterial and archaeal DNA were extracted using the PowerSoil DNA Isolation Kit (MoBio Laboratories, Carlsbad, CA; now Qiagen, Venlo, Netherlands).

For the HiSeq dataset, PCR, library preparation and sequencing was conducted by the Earth Microbiome Project using the Illumina HiSeq platform with (2x125bp) chemistry, with raw data available on Qiita (qiita.ucsd.edu) under the project ID 10895, prep ID 2439. For the MiSeq dataset, 16S rRNA gene amplicon libraries were processed at Penn State University and Oregon State University and sequenced on the Illumina MiSeq platform with V3 chemistry (2x300) at Rush University, Genomics and Microbiome Core Facility in Chicago. To compare between multiple GCMP sequence runs, all MiSeq data were sequenced by the same facility and chemistry. We also include 16S rDNA data for water samples from Varadero, Barú and Rosario collected in 2020(*22*). In 2023, corals from Colombia, west and east coast of Panamá and Hawai’i were processed for 16S rRNA gene amplicon sequencing at Penn State University. For each sample, a PCR reaction was performed using 1 μL of extracted DNA and 17 μL of master mix using AccuStart II Taq DNA Polymerase (Quantabio, Beverly, MA). Primers targeting 16S rRNA V4 gene region, with Illumina adapters were added in 1 μL of forward 515F(*94*) (5’ GTG YCA GCM GCC GCG GTA AA 3’) and 1 μL reverse primers 806R(*95*) (5’GGA CTA CNV GGG TWT CTA AT3’) for a 20 μL reaction per sample. Note each primer contains CS1 and CS2 linkers at the 5’ end which are universal primer sequences that are needed for MiSeq amplicon tagging and indexing(*95*, *96*). The first PCR run contains 30 cycles and primers. PCR amplifications consisted of a 3 min denaturation at 94 °C; 30 cycles of 45 s at 94 °C, 60 s at 50°C and 90 s at 72 °C; and 10 min at 72 °C. Evaluation of PCR products was conducted using gel electrophoresis and DNA concentrations were analyzed using the nanodrop bioanalyzer. Barcode adapter and pooling at equal concentrations was conducted by the sequencing facility at Rush.

### Sequence assembly, quality control and taxonomic assignment

MiSeq sequenced reads were demultiplexed and imported from the Illumina base space platform. FASTQ tools were used to remove barcode and sequence adapters and the Quantitative Insights into the Microbial Ecology Package (QIIME2; v2024.10) was used to process raw pair-end reads (*97*). Pair-end reads were trimmed, denoised, and chimera sequences filtered out before the merging of paired-end reads to generate amplicon sequence variants (ASVs) using the DADA2 plugin within QIIME2(*98*). DADA2 parameters were set to truncate base pair calls with a Phred score less than 20 based on FASTQC, resulting in an average ASV length of 292. Taxonomy for each ASV was done using a naive Bayes machine learning classifier within the q2-feature-classifier classify-sklearn pipeline to match reads with 99% identity to the SILVA (v.138) full length taxonomic reference database (Bokulich et al., 2018). Since mitochondrial reads are often mis-annotated and pass standard filtering approaches, coral mitochondrial reads were obtained from METAtaxa2 (*99*) and added to a SILVA reference. Using the VSEARCH plugin in QIIME2 with an extended taxonomic classifier, we removed ASVs identified as mitochondria or chloroplast(*100*). Bacterial phylogenies were subsequently built using MAFFT(*101*), which aligned sequences from the merged short-read sequences and fastTree2.1 (*102*) providing Maximum-likelihood trees using align-to-tree-mafft-fast tree pipeline in Qiime. Resulting output files were imported into R studio using the Phyloseq package. Following preprocessing and quality control in QIIME2 yielded 7,136,924 usable reads. Frequency of reads per sample ranged from 1 to 28268 with a median of 2,943, mean of 5,022. Overall, reads contributed to 94,925 unique ASV features from the MiSeq dataset.

### Sloan neutral model for microbial assemblages

To identify how neutral processes shape coral associated microbial assemblages across the GCMP, we evaluated and compared model fit with the Sloan Neutral Community Model (NCM) for prokaryotes(*33*) drafted in the R statistical language and published by (*103*). The model fits the observed prevalence of a microbial taxon (number of coral colonies found) across the meta-community and their mean relative abundance (average abundance across all colonies) using a migration parameter (m). This parameter represents the probability an individual dies or leaves the system and is replaced by dispersal from the source community (m) or reproduction from within the local community (1-m). This migration parameter (m) was calculated using non-linear least-squares using the minpack.lm package(*104*). The measured (m) was then used to calculate 95% binomial confidence intervals using the Wilson score (*105*) with the HMisc package in R(*106*). The overall fit of the data to the model was calculated using a generalized R-squared model by minimizing least squares to calculate model fit (R^2^) where R^2^ = 1 - squares of residuals / total sum squares(*107*). Taxa with an observed prevalence that fell within confidence intervals were labelled as ‘neutral’ taxa. Taxa with an observed prevalence above the predicted upper limit were classified as “above” taxa, and taxa with an observed prevalence below the predicted lower limit were classified as “below” taxa. Overall, after Bonferroni correction there is less than a 5% probability that the prevalence of a taxa that deviates from the neutral model occurred at random given the distribution of the entire microbial community.

### Statistical analysis

QIIME2 artifacts including ASV table (.qza files), taxonomy file (.tsv file), phylogeny (tree.nwk) artifacts and metadata mapping file (.txt) were imported into R studio using the Phyloseq 1.42.0 (*108*) package for statistical analysis. A completed phyloseq object was generated and used to rarefy sample to an even depth of 1000 using the rarefy_even_depth tool in phyloseq and agglomerated ASV to the family level before filtering outgroups and duplicated samples. We followed a similar procedure for the HiSeq dataset by importing a pre-processed OTU-table that was rarefied to 1000. We imported this dataset into R and agglomerated the working phyloseq object to the family level. Shannon–Wiener diversity index was calculated in R using the estimate_richness from the phyloseq package to compare alpha diversity. Linear regression analysis was used to test significant differences in alpha diversity between coral compartments, sampling expeditions and coral families. Principal coordinate analysis (PCA) was used to plot and compare beta diversity between coral compartments, families and sampling expeditions. A weighted Unifrac distance matrix was generated and compared using the vegan package in R(*109*). Statistical analysis was performed on the dissimilarity matrices using permutational multivariate analysis of variance (PERMANOVA) set to 1000 permutation to compare microbial communities between compartment, sampling expedition and coral family. Coral host diversity was calculated for each coral compartment from each sampling expedition to evaluate if host diversity influenced the fit to neutrality. Coral Faith pd(*110*) which considers phylogenetic distance between taxa was calculated using a published scleractinian tree(*111*). Linear regression analysis was used to compare co-variates of sample size and coral faith pd with neutral model fit (R^2^) and migration rate (m).

### Taxonomic comparative analysis

Within coral mucus, tissue and skeleton samples, inferred neutrality was assigned based on agreement with or significant deviations from the prevalence predicted from the NCM for each microbial taxon agglomerated at the family level. Bonferroni correction was used to ensure that inferred ‘above’ or ‘below’ taxa were not attributable to multiple comparisons. We note that this is a conservative test for taxa that deviate strongly from neutral predictions; it is likely that some taxa with only small deviations from neutrality are annotated as ‘neutral’ for purposes of the study. OTU-tables generated from neutral model results and coral compartment OTU-tables were referred to as pseudo-tables, and taxonomic diversity was calculated using observed count data using the estimate-richness tool in the phyloseq package in R. Statistical analysis was conducted between above, neutral and below assemblages using a Kruskal-Wallis rank-sum test conducted within each compartment. To evaluate which taxa was consistently predicted as above, neutral or ‘below taxa’ across compartments, a Venny diagram online tool (v.2.0.2) was used (Oliveros 2007/2015) to identify overlap between neutral categories within coral compartment.

### Functional comparative analysis

We utilized two functional annotation tools PICRUSt2(*41*) and BugBase(*44*) microbial functional annotation tool. In order to calculate differences between stochastic and deterministic taxa, we generated a pseudo-OTU table where within coral compartment, each sample was split into three pseudo samples that each contained above, below and ‘neutral taxa’. The three new otu-tables are merged to form a complete pseudo table for each compartment that contains samples with all pools of stochastic and deterministic taxa.

#### PICRUSt2

Each pseudo table was incorporated into the picrust2 functional annotation tool and pathway abundance tables were generated from pseudo-OTU-tables based on MetaCyc pathway ontology and higher pathway classifications(*42*). Pathway abundance data were imported into R for statistical analysis. To test differences between above, neutral and ‘below taxa’ within coral compartments, we ran differential abundance analysis between all pairwise groups (compartment x neutrality) using ANCOM-BC2 (Analysis of Compositions of Microbiomes with Bias Corrections 2; version 2.0.3 in R). Ancom-bc2 uses a linear model that corrects for errors that stem from uneven sampling bias. Pairwise analysis accounts for compositional bias and supports pairwise directional comparisons. The fix_formula parameter was set to group-1 (e.g., compartment-neutrality-1). Each block on the heatmap is a single comparison between group pairs and not across all neutral categories or coral compartments. Q-values represent p-values that were adjusted using (Holm/Benjamini-Hochberg) method to account for type I error that comes from testing multiple hypotheses. The effect sizes are reported as log-fold change in pathway abundances with the first group minus the second group. Warm colors in heatmap with a central dot that signifies a significant enrichment of a particular pathway within the first group. Cool colors with a central dot represent a significant enrichment of a given pathway in the second group.

#### Bugbase

For each functional trait respectively, proportions were compared across all compartments (mucus, tissue, skeleton) against the NCM (above, neutral, below) using an ordered beta regression (*45*). Combinations of compartment and neutral model fit were included as a fixed effect and sample IDs as a random intercept. Ordered beta regression models were generated in R using ordbetareg (v1.1.0; Kubinec, 2023) as a wrapper for brms(*112–114*) and the Stan probabilistic programming language. Four Markov Chain Monte Carlo (MCMC) chains were run with 4,000 iterations each (2,000 warmup iterations). Convergence was confirmed via R-hat values (R ^ = 1.00) and visual inspection of trace plots. To address divergent transitions, the adapt_delta parameter increased to 0.97. Groupwise significance across compartment and neutral model fit for each trait was calculated with a Bayesian Omnibus Wald Test using the emmeans package (*115*), allowing for an ANOVA-style assessment of fixed effects within the Bayesian framework. Post-hoc TukeyHSD tests were performed to determine significant pairwise differences between sample means using the R package multcompView (v0.1-10; Graves et al., 2026). Significant pairwise differences (p<0.05) across each functional trait are reported in SFig. 8 as different alphabets. All functional analysis Scripts and R code available on github.com/Chowe015/gcmp_analysis_2024.

## Acknowledgments

The authors would like to thank Stephen W. Schaeffer, George H. Perry, and Laura S. Weyrich, and Sofía Roitman for their support and mentorship. I would also like to thank our international collaborators for their help collecting coral samples from Colombia and Panama including Dr. Fernando Alberto Zapata Rivera, Dr. Elvira Maria Alvarado Chacón. I would like to thank the fishing community from Tierra Bomba, Colombia for their hospitality during field work. We also want to acknowledge Dr. Stefan Green and Kevin Kundstman at Rush University of consistent sequencing support throughout the GCMP projects. We would also like to acknowledge the late Eric Crandall and his family Mira and Sharifa G. Crandall for foundational mentorship, community and support on this manuscript. He will be deeply missed. Lastly, we are profoundly grateful to all the the Medina lab members that assisted one way or another.

## Data Availability

Amplicon sequence reads from the MiSeq platform were uploaded to NCBI under Bioproject PRJNA1537229. Amplicon sequence reads from Pollock et al. 2018 sequenced on a MiSeq platform can be found on NCBI under Bioproject PRJEB28183. The previously reported HiSeq dataset of coral microbial amplicon sequence reads was uploaded to Qitta (qiita.ucsd.edu) under project ID 10895, prep ID 3439.

## Code Availability

Bioinformatic workflow and scripts used to perform statistical analysis can be found on Github repository: github.com/Chowe015/gcmp_analysis_2024

## Manuscript Contributions

The “Global Coral Microbiome Project” was designed through NSF funds to, RVT, MM and JRZ. RM, FJP, BLW, MM, JBL, RVT, JRZ, CNH contributed to sample and data collection. RM, FLP, SS, CNH processed samples and sequencing. Bioinformatic processing and sequence data management was completed by BG, CNH, VL, JRZ. Conceptual input for this manuscript was provided by EC, CNH, VL, MM, RVT, SC, JRZ. Statistical analyses and initial draft writing were completed by CNH, VL, MM, EC, JRZ, BG. Figures were produced by CNH, VL, JRZ. All authors contributed to manuscript editing and finalization.

